# PPM1D Gain-of-Function Variants Attenuate DNA Damage Response Signaling in Human Neural Cells

**DOI:** 10.64898/2026.12.11.772945

**Authors:** Anjana Soorajkumar, Erika M. Pedrosa, Hillary Guzik, Claire Lee, Herbert M. Lachman

## Abstract

**Introduction:** Jansen-de Vries syndrome (JdVS) is a neurodevelopmental disorder caused by heterozygous truncating variants in the last and penultimate exons of *PPM1D* that produce C-terminally truncated proteins with increased protein stability and phosphatase activity. PPM1D is an established negative regulator of the DNA damage response (DDR), but the effects of JdVS-associated PPM1D gain-of-function (GOF) on DDR signaling in human neural cells remain poorly understood.

**Methods:** We characterized DDR signaling in induced pluripotent stem cell (iPSC)-derived neural progenitor cells (NPCs) and glutamatergic neurons using patient-derived and CRISPR-engineered lines carrying heterozygous truncating *PPM1D* variants (*PPM1D*^+/tr^), alongside matched wild-type (WT) controls. Cells were exposed to etoposide to induce DNA double-strand breaks, and nuclear fluorescence intensities of γH2AX, 53BP1, and phospho-p53 were quantified by immunocytochemistry at defined time points after etoposide treatment, with or without the PPM1D inhibitor GSK2830371.

**Results:** *PPM1D*^+/tr^ NPCs and neurons exhibited attenuated γH2AX accumulation and altered recovery following etoposide-induced DNA damage. Treatment with GSK2830371, an allosteric PPM1D inhibitor, increased γH2AX accumulation in *PPM1D*^+/tr^ NPCs and neurons in a dose-dependent manner. In addition, GSK2830371 increased nuclear 53BP1 fluorescence in *PPM1D*^+/tr^ NPCs at 37 nM. In contrast, no statistically significant differences in nuclear phospho-p53 fluorescence intensity were detected between WT and *PPM1D*⁺/ᵗʳ cells at any time point in the pooled analysis.

**Conclusion:** These findings identify altered γH2AX signaling as a cellular consequence of PPM1D GOF in human iPSC-derived neural cells and demonstrate that this phenotype is pharmacologically modifiable, providing a potential cellular link between PPM1D dysregulation and altered DDR signaling in JdVS. The impact of these findings on the neurodevelopmental features of JdVS remains to be determined.

## Introduction

Neurodevelopmental disorders (NDDs) comprise a heterogeneous group of conditions arising from disruption of essential cellular processes that govern brain development and function. Genetic studies increasingly implicate pathways regulating genome maintenance, transcription, and cellular stress responses, in addition to synaptic signaling mechanisms traditionally associated with these disorders^1–4^. Despite rapid advances in exome and genome sequencing and the identification of hundreds of candidate genes, translating genetic variation into mechanistic insight and developing clinical applications remain major challenges^1,2,4–6^. The convergence of many NDD-associated genes on stress-response pathways suggests that impaired coordination of cellular stress responses may represent a common pathogenic mechanism across diverse conditions^1–4^.

Among these pathways is the DNA damage response (DDR), a key regulator of genomic integrity and cellular homeostasis^7,8^. The DDR orchestrates the detection of DNA lesions, activation of checkpoint pathways, and repair processes, as well as transcriptional and cell-fate responses^8,9^. In the developing nervous system, proliferating neural progenitors experience replication stress, while post-mitotic neurons accumulate endogenous DNA lesions, including oxidative and activity-induced breaks^10,11^. A recent study also identified persistent DNA double-strand breaks in hippocampal neurons hours after learning in mice, followed by activation of TLR9-dependent signaling involved in DNA repair, learning-induced changes in gene expression, and memory formation^12^. Perturbation of DDR signaling can lead to genomic instability, transcriptional dysregulation, and aberrant differentiation, thereby altering developmental trajectories^9,13^. Mutations in DDR genes such as ATM, ATR, and NBN are associated with disorders involving neurological and developmental abnormalities^9,13^. Disruption of these pathways may therefore impair neuronal differentiation, survival, and network formation, providing a link between cellular stress dysregulation and neurodevelopmental phenotypes.

Genetic disorders affecting these pathways provide valuable frameworks for investigating how DDR dysregulation contributes to disease. Jansen-de Vries syndrome (JdVS) is an autosomal dominant NDD caused by heterozygous truncating variants in *PPM1D*, which occur in the last and penultimate exons, escape nonsense-mediated decay, and yield C-terminally truncated PPM1D proteins with gain-of-function (GOF) activity^14–16^. Previous studies of C-terminal *PPM1D* truncating variants, particularly in cancer models, have demonstrated increased protein stability and altered DDR signaling, supporting their classification as GOF variants^15,17^. Clinically, JdVS is characterized by intellectual disability, hypotonia, behavioral problems, and gastrointestinal dysfunction, including cyclic vomiting syndrome^14–16^.

*PPM1D* encodes a p53-inducible serine/threonine phosphatase, also known as WIP1. Under normal physiological conditions, PPM1D negatively regulates DDR signaling by dephosphorylating multiple substrates, including p53, ATM, CHK1, CHK2, and H2AX^18–20^, resulting in a termination of cell cycle checkpoints and returning the cell to its pre-stress homeostatic state^19^. Truncating *PPM1D* GOF variants, including those affecting the C-terminal region, have been characterized in cancer models, where PPM1D hyperactivity suppresses checkpoint function and enhances survival following genotoxic stress^18,21^. The effects of PPM1D GOF on DDR signaling in human neural progenitor cells (NPCs) and glutamatergic neurons remain poorly understood.

Here, we use human induced pluripotent stem cell (iPSC)-derived neural models, including NPCs and neurons, carrying JdVS-associated heterozygous truncating *PPM1D* variants (*PPM1D*^+/tr^) to investigate how PPM1D hyperactivity perturbs DNA damage signaling. We hypothesize that elevated PPM1D activity dampens DDR signaling in neural cells, and that pharmacological inhibition of PPM1D can modify this dysregulated signaling. This study provides insight into how PPM1D GOF alters DDR signaling in these models and supports further investigation of pharmacological PPM1D modulation in JdVS.

## Methods

### iPSC lines and *PPM1D* variants

Human iPSC lines carrying JdVS-associated heterozygous truncating *PPM1D* variants and corresponding control lines were used in this study. The study included two patient-derived lines and a CRISPR-engineered isogenic line, each with a matched control, representing three independent *PPM1D* variants. One patient-derived line was generated from a male with a de novo exon 5 truncating variant (c.1210C>T; p.Q404X) and was compared with an iPSC line derived from his typically developing brother. The second patient was mosaic for a de novo exon 6 truncating variant (c.1535delA; p.N512Ifs*2). From this individual, a variant-containing iPSC line and an isogenic control line (containing two wild-type copies of *PPM1D*) were isolated. In addition, a CRISPR-engineered truncating variant (c.1205delA; p.N402Ifs*7) was generated in iPSCs from a typically developing control and compared with its isogenic control^22^. Variant status of all iPSC lines was confirmed by Sanger sequencing. Participants or their guardians provided written informed consent the study was approved by the Institutional Review Board (IRB) of Albert Einstein College of Medicine (2022-14636).

### Generation and characterization of iPSCs from peripheral blood CD34^+^ cells

Human iPSC lines were generated from peripheral blood CD34^+^ hematopoietic stem/progenitor cells using the CytoTune-iPS 2.0 Sendai Reprogramming Kit (Invitrogen), according to the manufacturer’s protocol. All iPSC lines were capable of differentiating into the three germ layers and showed no residual expression of Sendai reprogramming factors. Cytogenetic analysis showed no clonal chromosomal abnormalities. Detailed procedures are provided in the Supplementary Methods.

### CRISPR-Cas9 generation of the *PPM1D* isogenic line

A heterozygous truncating variant in exon 5 of *PPM1D* (c.1205delA; p.N402Ifs*7) was generated in a control human iPSC line using CRISPR-Cas9 gene editing. sgRNAs were cloned into pSpCas9(BB)-2A-Puro (Addgene plasmid #48139) for co-expression with Cas9 following the protocol described by Ran et al. (2013)^23^. The resulting construct was introduced into control iPSCs using Lipofectamine Stem Reagent (Thermo Fisher Scientific), followed by puromycin selection and clonal expansion. Puromycin-resistant colonies were manually isolated and screened by Sanger sequencing. Potential positive clones were further evaluated using the Original TA Cloning Kit (Invitrogen, catalog no. K2040-40). Detailed cloning, transfection, selection, and validation procedures are provided in the Supplementary Methods.

### Differentiation of iPSCs into neural progenitor cells

iPSCs were differentiated into NPCs using the STEMdiff SMADi Neural Induction Kit (STEMCELL Technologies, catalog no. 08581) according to the manufacturer’s instructions. Following neural induction, NPCs were expanded and maintained using STEMdiff Neural Progenitor Medium (STEMCELL Technologies, catalog no. 05833). NPC identity was assessed by immunocytochemistry for Nestin, Vimentin, and SOX2 expression before use in DNA damage response experiments.

### Differentiation of iPSCs into glutamatergic neurons

iPSCs were maintained as previously described^22^. Glutamatergic neuronal differentiation was induced using a protocol developed by Zhang et al., in which differentiation is driven by overexpression of the transcription factor NGN2^24^. A Tet-inducible expression system was introduced using lentiviral particles prepared from the plasmid vectors pLV_TRET_hNGN2_UBC_Puro (Addgene plasmid #61474) and FUdeltaGW-rtTA (Addgene plasmid #19780), followed by puromycin selection of transduced iPSCs and doxycycline-induced neuronal differentiation. Cells were subsequently maintained under neuronal differentiation conditions and analyzed on approximately day 24 of differentiation. This protocol yields cultures highly enriched in glutamatergic neurons. Detailed culture and differentiation procedures are provided in the Supplementary Methods.

### DNA damage induction

NPCs and neurons were exposed to 20 µM etoposide for one hour to induce DNA double-strand breaks. Following treatment, cells were washed with DMEM/F12 and either fixed immediately (0 hour) or allowed to recover in fresh culture medium for 30 min or 4 h before downstream analysis.

### Pharmacological inhibition of PPM1D

Cells were treated with the selective PPM1D inhibitor GSK2830371 (37 nM and 333 nM) for 24 hours prior to DNA damage induction and maintained in inhibitor-containing medium throughout the experiment. Effects of PPM1D inhibition on DNA damage signaling were assessed as described below^25,26^. Vehicle control cells were treated with DMSO at the same final concentration. Inhibitor experiments were analyzed following a 30-min recovery period after etoposide washout.

### Immunocytochemistry

Cells were washed with DPBS and fixed in cold 4% paraformaldehyde for 15 minutes at room temperature. Following fixation, cells were permeabilized and blocked in 0.1% Triton X-100 in DPBS supplemented with 3% goat serum for 1 hour. Primary antibodies against γH2AX (Ser139; 1:500), 53BP1 (1:500), phospho-p53 (Ser 15, 1:100), vimentin (1:200), and α-tubulin (YOL1/34; 1:200) were diluted in antibody buffer and incubated overnight at 4°C. After washing, cells were incubated with Alexa Fluor-conjugated secondary antibodies (1:500) for 1 hour at room temperature, washed, and counterstained with DAPI (ProLong Gold Antifade Mountant).

### Image acquisition and analysis

Images were acquired using a Leica STELLARIS confocal microscope under identical acquisition settings across experimental conditions. Z-stacks were collected, and images were processed using ImageJ. Nuclear fluorescence intensities of γH2AX, 53BP1, and phospho-p53 were quantified per cell within DAPI-defined nuclear regions using Volocity image analysis software. For γH2AX recovery experiments, fluorescence intensities were normalized to the mean WT DMSO control. For inhibitor experiments, γH2AX and 53BP1 intensities were normalized to the mean WT etoposide-treated control within each cell-line pair. Phospho-p53 fluorescence intensities were normalized to the mean WT DMSO control within each cell type and cell-line pair before pooling NPC and neuronal data. A minimum of 75 cells per condition were analyzed. Image acquisition and analysis were performed in a blinded manner. Each plotted data point represents the mean nuclear fluorescence intensity of 7–10 cells.

### PPM1D structural modeling and visualization

Predicted structures of WT PPM1D and the JdVS-associated variants p.Q404X, p.N402Ifs*7, and p.N512Ifs*2 were generated using ColabFold^27^ and visualized using UCSF ChimeraX^28^. Structural superposition of WT and p.Q404X was performed using UCSF ChimeraX, and Cα root-mean-square deviation (RMSD) was calculated for both the pruned atom pairs and all matched pairs. GSK2830371 was docked to the predicted WT and p.Q404X structures using AutoDock Vina^29^ with the search space restricted to the previously proposed hinge–flap allosteric region^30^. The pose with the most favorable predicted docking score was selected, and residues within 4 Å of the modeled inhibitor were identified for visualization. Docking scores were interpreted descriptively rather than as experimentally determined binding affinities. Detailed modelling and docking parameters are provided in the Supplementary Methods. Results are shown in Supplementary Figure S1 and S2.

### Statistical analysis

Experiments were performed with biological replicates as indicated in the figure legends. Data are presented as mean ± SEM. Statistical analyses were conducted using GraphPad Prism (version 10.6.1). Statistical significance was assessed using Student’s t test.

## Results

### Truncating *PPM1D* variants attenuate γH2AX accumulation following etoposide-induced DNA damage

To examine how JdVS-associated *PPM1D* variants alter the DDR in human neural cells, iPSC-derived NPCs and neurons were exposed to etoposide (20 μM, one hour), and nuclear γH2AX fluorescence intensity was quantified by immunocytochemistry. Neurons were analyzed immediately after etoposide washout (0 hour) and following 30 minutes or 4 hours of recovery, as shown in Figure 1. As expected, etoposide markedly increased γH2AX in WT neurons. In contrast, etoposide-induced γH2AX was significantly lower in *PPM1D*⁺/ᵗʳ neurons than in WT neurons (0 h, P < 0.001; 30 min, P < 0.01; shown in Fig. 1b), consistent with previous studies demonstrating that increased PPM1D phosphatase activity can attenuate H2AX phosphorylation. To test the effect of PPM1D inhibition, NPCs (shown in Fig. 2) and neurons (shown in Fig. 3) were analyzed following a 30-min recovery period after etoposide washout, with or without GSK2830371 (37 nM or 333 nM). In every experiment, *PPM1D*^+/tr^ cells were compared with WT controls.

**Fig. 1.**
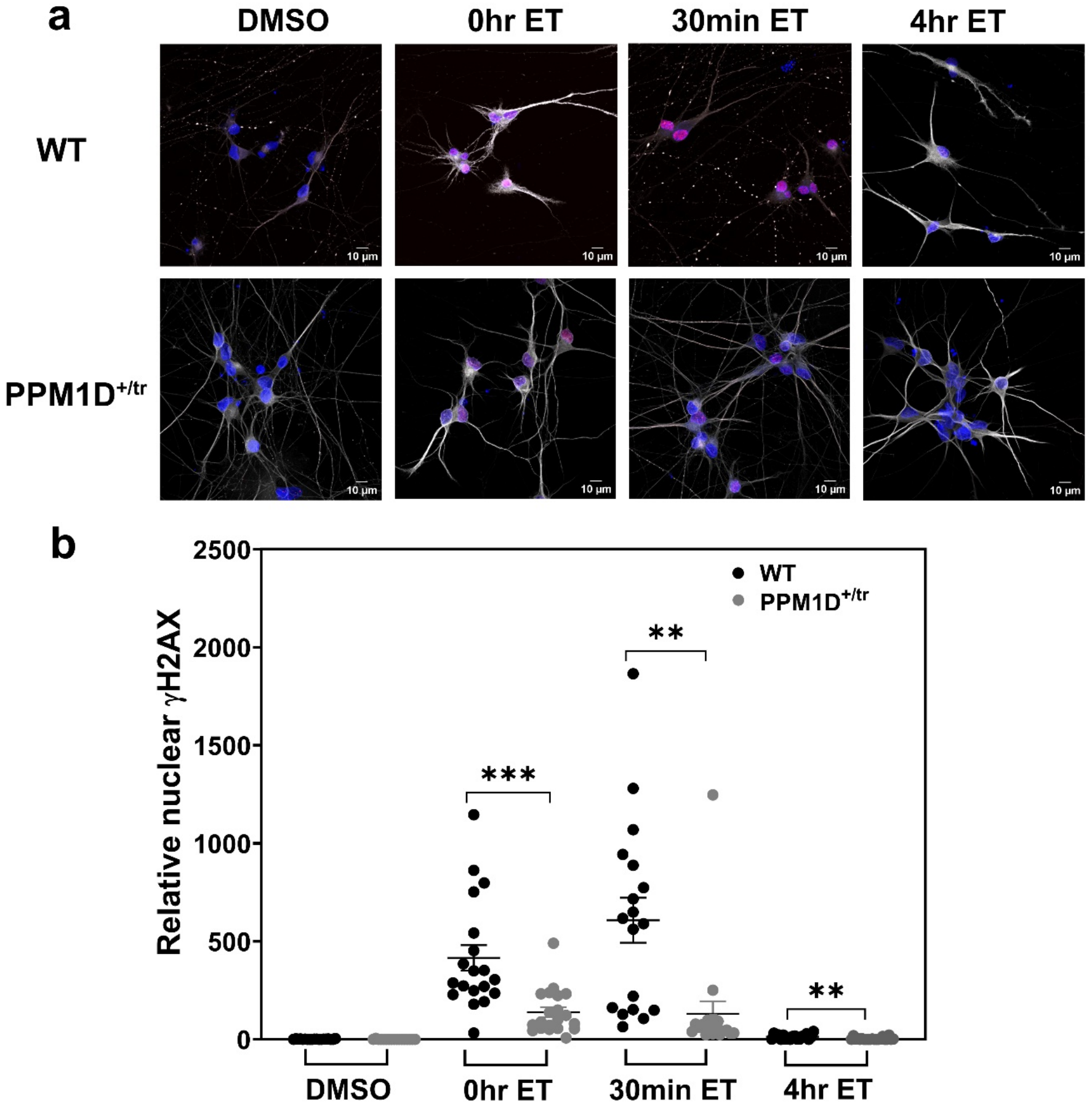
*PPM1D* GOF attenuates γH2AX accumulation in neurons following etoposide treatment. **(a)** Representative confocal images of WT and *PPM1D*^+/tr^ neurons treated with DMSO or etoposide (ET; 20 μM, 1 h) and fixed immediately after ET washout (0 h) or following 30 min or 4 h of recovery. γH2AX (magenta), anti-α-tubulin (YOL1/34; white), and DAPI (blue). Scale bar, 10 μm. **(b)** Nuclear γH2AX fluorescence intensity normalized to the mean WT DMSO control within each cell-line pair (WT DMSO = 1). Each dot represents the mean nuclear fluorescence intensity of 7–10 cells. Data are presented as mean ± SEM from three independent *PPM1D* variant/control cell-line pairs (n = 3). Brackets indicate WT versus *PPM1D*^+/tr^ comparisons. Statistical significance was assessed using Student’s *t* test (\*\**P* ≤ 0.01, \*\*\**P* ≤ 0.001).

**Fig. 2.**
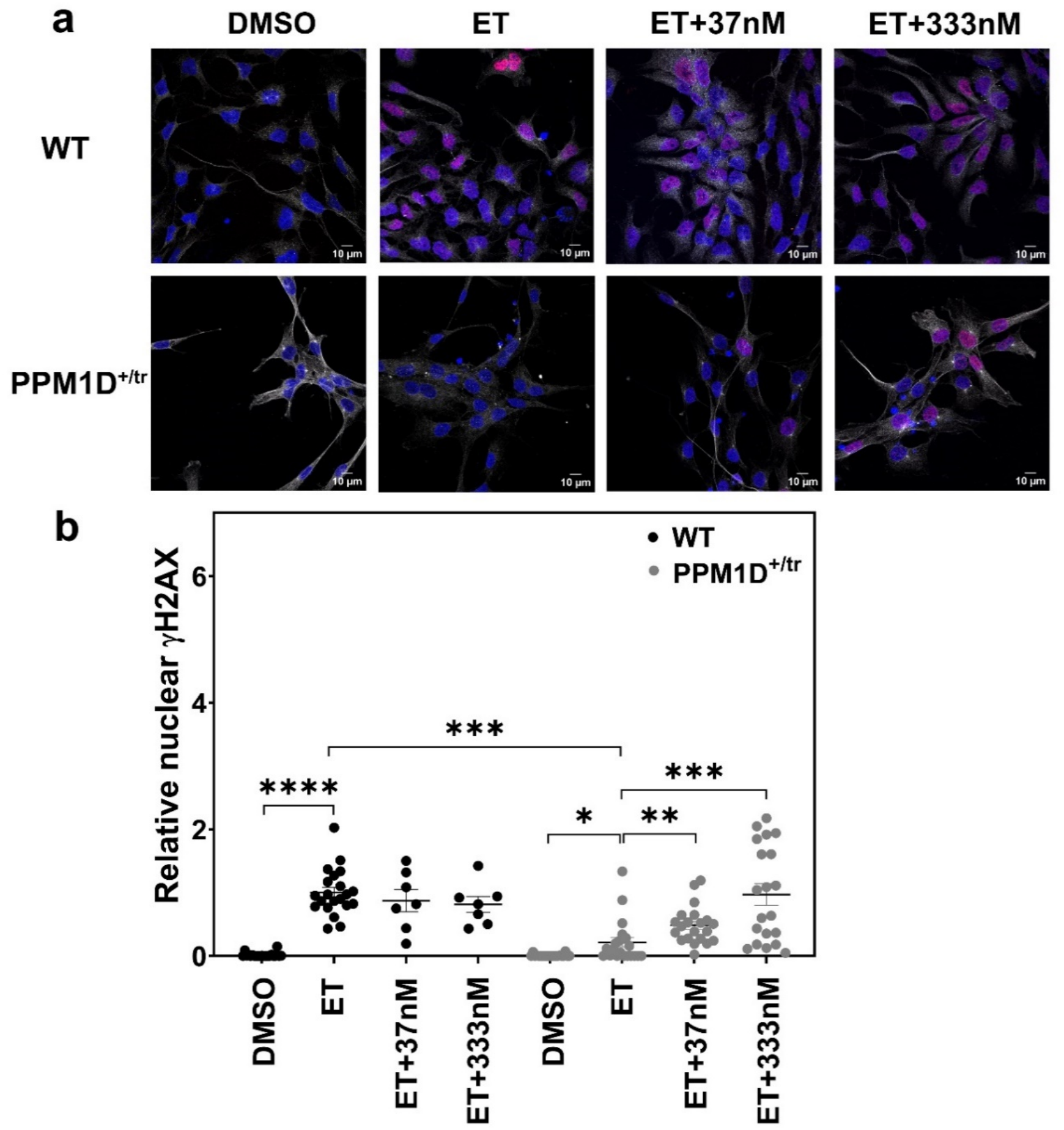
Pharmacological inhibition of PPM1D increases γH2AX accumulation in *PPM1D*^+/tr^ neural progenitor cells. **(a)** Representative confocal images of WT and *PPM1D*^+/tr^ neural progenitor cells (NPCs) treated with DMSO or etoposide (ET; 20 μM, 1 h), pretreated with or without GSK2830371 (37 or 333 nM) for 24 h before etoposide exposure, followed by 30 min of recovery. GSK2830371 was maintained during etoposide treatment and recovery. γH2AX (magenta), vimentin (white), and DAPI (blue). Scale bar, 10 μm. **(b)** Nuclear γH2AX fluorescence intensity normalized to the mean WT + ET control within each cell-line pair (WT + ET = 1). Each dot represents the mean nuclear fluorescence intensity of 7–10 cells. Data are presented as mean ± SEM from three independent *PPM1D* variant/control cell-line pairs (n = 3). Brackets indicate the comparisons shown, including inhibitor-treated versus ET-only *PPM1D*^+/tr^ cells. Statistical significance was assessed using Student’s *t* test (\**P* ≤ 0.05, \*\**P* ≤ 0.01, \*\*\**P* ≤ 0.001, \*\*\*\**P* ≤ 0.0001).

**Fig. 3.**
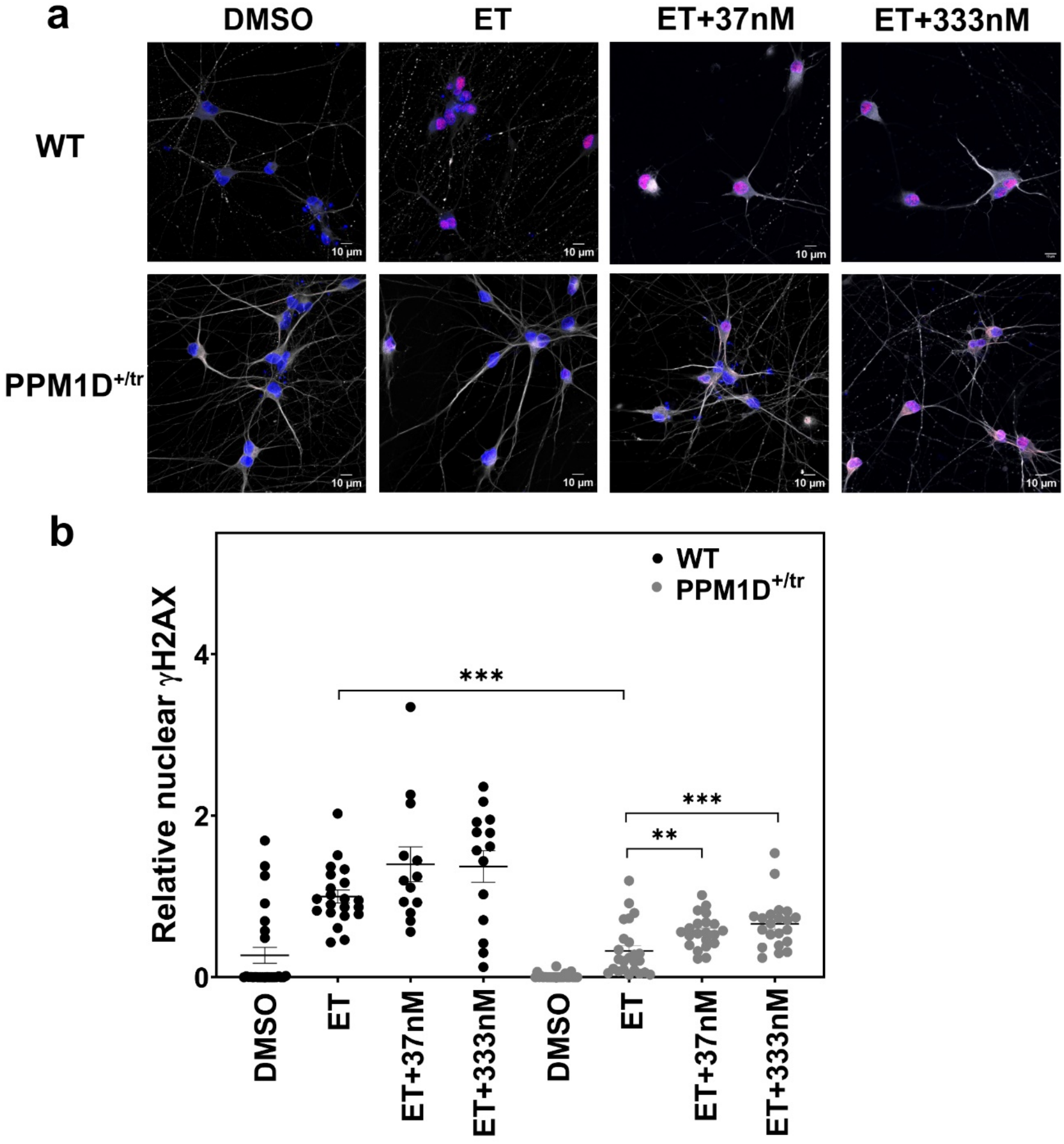
Pharmacological inhibition of PPM1D increases γH2AX accumulation in *PPM1D*^+/tr^ neurons. **(a)** Representative confocal images of WT and PPM1D+/tr neurons treated with DMSO or etoposide (ET; 20 μM, 1 h), pretreated with or without GSK2830371 (37 or 333 nM) for 24 h before etoposide exposure, followed by 30 min of recovery. GSK2830371 was maintained during etoposide treatment and recovery. γH2AX (magenta), anti-α-tubulin (YOL1/34; white), and DAPI (blue). Scale bar, 10 μm. **(b)** Nuclear γH2AX fluorescence intensity normalized to the mean WT + ET control within each cell-line pair (WT + ET = 1). Each dot represents the mean nuclear fluorescence intensity of 7–10 cells. Data are presented as mean ± SEM from three independent PPM1D variant/control cell-line pairs (n = 3). Brackets indicate comparisons between WT + ET and *PPM1D*^+/tr^ + ET and between inhibitor-treated and ET-only *PPM1D*^+/tr^ cells. Statistical significance was assessed using Student’s *t* test (\*\**P* ≤ 0.01, \*\*\**P* ≤ 0.001).

In WT NPCs, etoposide strongly increased γH2AX relative to DMSO, which showed negligible γH2AX (shown in Fig. 2b, *P* < 0.0001); a similar increase was apparent in WT neurons (shown in Fig. 1b, 3b). *PPM1D***⁺/ᵗʳ** cells showed significantly lower etoposide-induced γH2AX than WT cells: in neurons at 0 h (*P* < 0.001) and 30 min (*P* < 0.01) (shown in Fig. 1b), in NPCs at 30 min (shown in Fig. 2b, *P* < 0.001), and in neurons in the inhibitor experiment at 30 min (shown in Fig. 3b, *P* < 0.001). Etoposide still raised γH2AX above DMSO in *PPM1D***⁺/ᵗʳ** NPCs, but only modestly (shown in Fig. 2b, *P* < 0.05). As shown in Figure 1b, γH2AX in WT cells was elevated at 0 h and 30 min and near baseline at 4 h, whereas in *PPM1D***⁺/ᵗʳ** neurons it remained attenuated at 0 h and 30 min and was near baseline at 4 h, with a small but statistically significant difference in γH2AX fluorescence intensity between WT and *PPM1D*⁺/ᵗʳ neurons at 4 h (shown in Fig. 1b, P < 0.01). This phenotype was observed in both CRISPR-engineered isogenic and patient-derived line sets.

### Pharmacological inhibition of PPM1D increases γH2AX signaling in *PPM1D*^+/tr^ neural cells

Having established attenuated γH2AX signaling in *PPM1D*^+/tr^ cells, we asked whether this phenotype was modifiable by PPM1D inhibition. WT and *PPM1D*^+/tr^ cells were pretreated with GSK2830371 (37 nM or 333 nM) for 24 h before etoposide treatment, followed by a 30-min recovery period after etoposide washout (shown in Fig. 2, 3).

As shown in Figure 2b, GSK2830371 increased etoposide-induced γH2AX in *PPM1D*^+/tr^ cells at 37 nM (*P* < 0.01) and 333 nM (*P* < 0.001) compared with *PPM1D*^+/tr^ etoposide alone. At 333 nM, γH2AX approached the level seen in WT etoposide-treated NPCs. In WT NPCs, neither concentration significantly changed etoposide-induced γH2AX.

As shown in Figure 3b, GSK2830371 likewise increased γH2AX in *PPM1D*^+/tr^ cells at 37 nM (*P* < 0.01) and 333 nM (*P* < 0.001) compared with *PPM1D*^+/tr^ etoposide alone, but levels stayed below those of WT etoposide-treated neurons. In WT neurons, GSK2830371 did not produce a significant change at either concentration, although values were more variable.

Together, PPM1D inhibition increased γH2AX in *PPM1D*^+/tr^ NPCs and neurons, with the response at 333 nM approaching the WT etoposide-treated level in NPCs and remaining lower in neurons, and no significant effect in WT cells.

### 53BP1 and phospho-p53 responses following etoposide-induced DNA damage

To further examine DDR-associated signaling, nuclear fluorescence intensities of 53BP1 and phospho-p53 were assessed in WT and *PPM1D*^+/tr^ neural cells (shown in Fig. 4a,b).

**Fig. 4.**
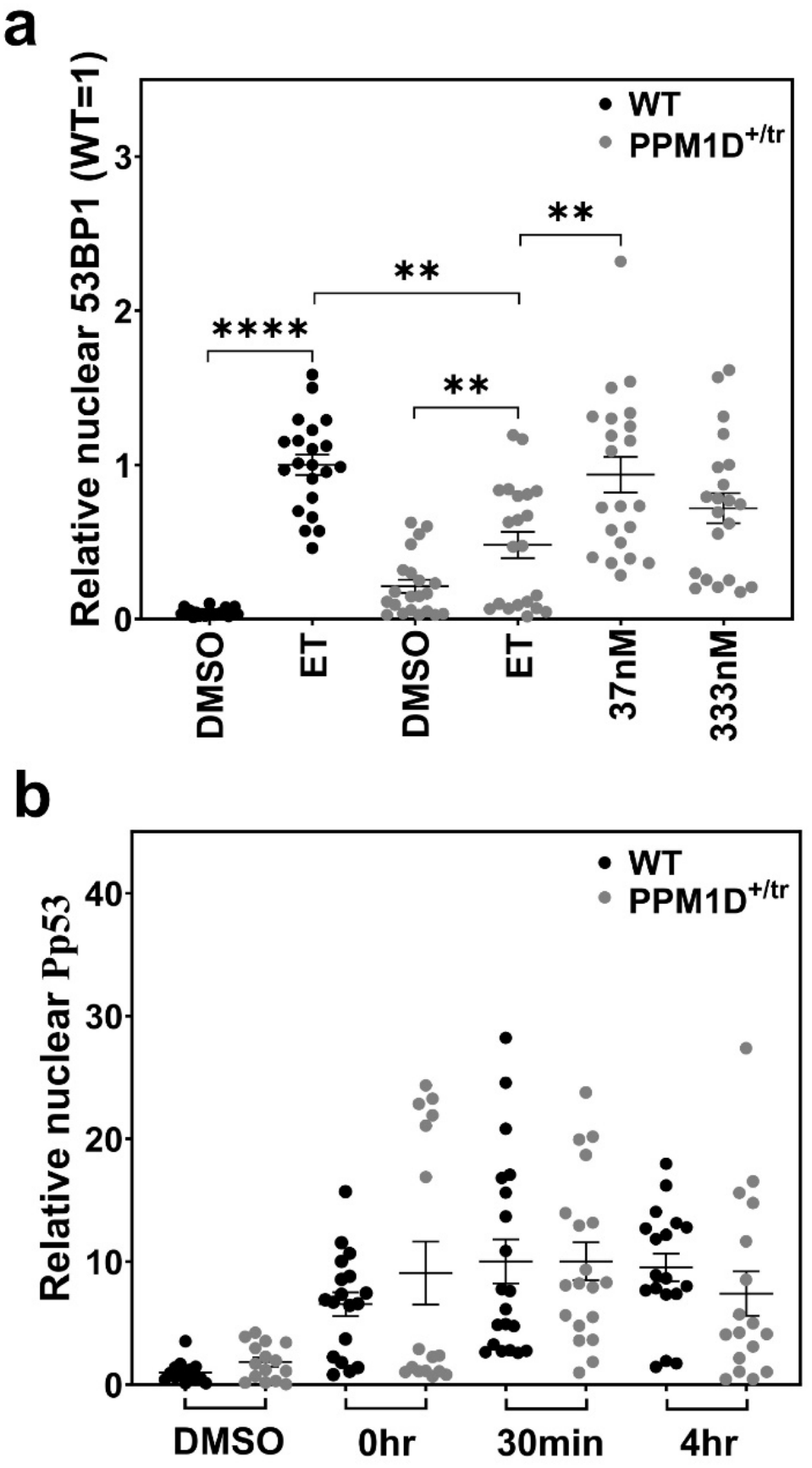
53BP1 and phospho-p53 responses following etoposide-induced DNA damage in *PPM1D*^+/tr^ neural cells. **(a)** Nuclear 53BP1 fluorescence intensity in WT and *PPM1D*^+/tr^ NPCs treated with DMSO or etoposide (ET; 20 μM, 1 h), with or without 24 h pretreatment with GSK2830371 (37 or 333 nM), followed by 30 min of recovery. GSK2830371 was applied only to *PPM1D*^+/tr^ cells and maintained during etoposide treatment and recovery. Intensities were normalized to the mean WT + ET control within each cell-line pair (WT + ET = 1). Data represent three independent variant/control cell-line pairs (n = 3). Brackets indicate the comparisons shown (\*\**P* ≤ 0.01, \*\*\*\**P* ≤ 0.0001). **(b)** Nuclear phospho-p53 fluorescence intensity in WT and PPM1D+/tr NPCs and glutamatergic neurons following etoposide treatment (20 μM, 1 h) and fixation immediately after etoposide washout (0 h) or following 30 min or 4 h of recovery. Measurements were normalized to the mean WT DMSO control within each cell type and cell-line pair before pooling. The analysis included two neuronal variant/control pairs and one NPC variant/control pair. No statistically significant genotype differences were detected at the examined recovery time points.

As shown in Figure 4a, etoposide increased nuclear 53BP1 in WT NPCs (*P* < 0.0001) and in *PPM1D*^+/tr^ NPCs (*P* < 0.01), but the etoposide-induced level was significantly lower in *PPM1D*^+/tr^ NPCs than in WT NPCs (*P* < 0.01). Interestingly, in DMSO treated cells, *PPM1D*^+/tr^ NPCs showed higher nuclear 53BP1 intensity than WT NPCs. Like the γH2AX findings, GSK2830371 at 37 nM increased etoposide-induced 53BP1 in *PPM1D*^+/tr^ NPCs compared with *PPM1D*^+/tr^ etoposide alone (*P* < 0.01); 333 nM produced a smaller, non-significant increase. WT cells were not treated with inhibitor in this experiment.

Figure 4b presents the phospho-p53 measurements at 0 h, 30 min, and 4 h after etoposide washout. The analysis included two independent neuron variant/control pairs and one NPC variant/control pair, with measurements normalized as described in the Methods. Data from NPCs and neurons were pooled for the comparison. No statistically significant differences in phospho-p53 fluorescence intensity were detected between WT and *PPM1D*^+/tr^ cells at any time point.

### Structural modeling of WT and truncated PPM1D

ColabFold-predicted structures of WT PPM1D and the three JdVS-associated truncating variants (p.Q404X, p.N402Ifs*7, and p.N512Ifs*2) retained the catalytic core, including the hinge (residues 150–166) and flap (residues 219–295) regions, despite differences in their C-terminal sequences (Supplementary Fig. S1). Structural superposition of WT and p.Q404X showed close similarity within the aligned conserved region (pruned Cα RMSD = 0.900 Å across 316 matched atom pairs), whereas the RMSD across all 403 matched atom pairs was 9.536 Å. The predicted p.Q404X structure showed a more extended, outward-projecting conformation of the N-terminal loop (residues 39–95) compared with WT.

Molecular docking using AutoDock Vina within a search region centered on the previously proposed hinge–flap interface positioned GSK2830371 near this region in both WT and p.Q404X PPM1D. In the selected p.Q404X docking model, residues within 4 Å of the inhibitor included residues from the hinge and flap regions and adjacent portions of the protein (Supplementary Fig. S2).

## Discussion

The DDR is essential for maintaining genomic integrity and coordinating cellular responses to genotoxic stress, particularly in the developing nervous system, where neural progenitors and post-mitotic neurons encounter endogenous sources of DNA damage^9^. DNA double-strand breaks induce phosphorylation of histone H2AX in surrounding chromatin to form γH2AX, facilitating the recruitment of downstream DDR factors^31^. PPM1D negatively regulates this signaling through dephosphorylation of γH2AX and other checkpoint components, including p53^18,20,32^. Increased PPM1D function would therefore be expected to attenuate phosphorylation-dependent DDR signaling following genotoxic stress.

We previously identified candidate ultrarare variants affecting DDR genes, including *PPM1D*, *ATM*, ATR, and members of the Fanconi anemia complex, in individuals with Pediatric Acute-onset Neuropsychiatric Syndrome (PANS) and acute behavioral regression in autism and other NDDs^33^. A subsequent study identified additional ultrarare variants affecting DDR and mitochondrial pathways^34^. These genetic observations motivated further investigation of DDR signaling in human neural cells carrying JdVS-associated *PPM1D* truncating variants.

In this study, etoposide-induced γH2AX fluorescence was reduced in *PPM1D*^⁺/ᵗʳ^ NPCs and neurons compared with matched WT controls (shown in Fig. 1–3). These findings are consistent with biochemical studies demonstrating direct dephosphorylation of γH2AX by PPM1D^18,32^ and with work characterizing its broader substrate spectrum^20^. Previous studies in cancer and hematopoietic models have shown that C-terminally truncated PPM1D can attenuate checkpoint signaling and promote cellular survival following genotoxic stress^17,35^. Our findings extend these observations to human neural cells differentiated from patient-derived and CRISPR-engineered iPSC lines. However, reduced γH2AX fluorescence reflects altered signaling and does not establish whether DNA break formation or repair differs between genotypes.

In neurons, γH2AX fluorescence was lower in *PPM1D*^⁺/ᵗʳ^ cells immediately after etoposide washout (0 h) and following 30 min of recovery, with both WT and *PPM1D*^⁺/ᵗʳ^ approaching baseline by 4 h (shown in Fig. 1). This indicates attenuation during the early DDR response rather than demonstrating altered DNA repair kinetics. Physiological neuronal activity can induce transient DNA double-strand breaks^11^, and activity-induced breaks have been implicated in neuronal gene expression^10^. Endogenous DNA single-strand breaks and their repair have also been identified at neuronal enhancers^36^. In addition, DNA double-strand breaks and associated changes in gene expression have been implicated in contextual fear conditioning and memory formation in mice^12^. Although our experiments used etoposide-induced DNA damage, these studies raise the possibility that altered PPM1D-dependent DDR signaling in response to DNA-damaging cellular stress may also affect neuronal responses to endogenous DNA damage, a hypothesis that remains to be investigated.

Pharmacological inhibition of PPM1D increased γH2AX fluorescence in *PPM1D*^⁺/ᵗʳ^ NPCs and neurons following etoposide treatment. GSK2830371 increased γH2AX at both 37 nM and 333 nM, whereas no statistically significant change was detected in WT cells (shown in Fig. 2, 3). At 333 nM, γH2AX fluorescence in NPCs approached the WT etoposide-treated level, whereas the response in neurons remained lower. This difference may reflect cell-type-dependent regulation of DDR signaling, although the underlying mechanisms remain unknown. These findings are consistent with previous studies demonstrating sensitivity to PPM1D inhibition in hematopoietic cells carrying truncating variants^35^ and enhanced DDR signaling following PPM1D inhibition in diffuse intrinsic pontine glioma models^37^.

Previous biochemical studies have demonstrated that GSK2830371 inhibits PPM1D through an allosteric mechanism, with the hinge region playing an important role in high-affinity inhibitor binding and the flap region contributing to conformational regulation^26,38^. Our structural predictions showed that all three truncated variants retained the catalytic core, including the hinge (residues 150–166) and flap (residues 219–295) regions, despite differences in their C-terminal sequences compared with WT PPM1D (Supplementary Fig. S1). Structural superposition of WT and p.Q404X showed a closely aligned catalytic core, whereas the N-terminal loop (residues 39–95) showed a more extended predicted conformation in p.Q404X. Molecular docking using a search space restricted to the previously proposed hinge–flap region positioned GSK2830371 near this interface in both WT and p.Q404X (Supplementary Fig. S2). These structural findings are consistent with PPM1D inhibition as a plausible explanation for the increased γH2AX fluorescence following GSK2830371 treatment, although the computational models do not establish direct inhibitor binding to the truncated proteins or fully explain the cellular responses observed.

In NPCs, etoposide-induced nuclear 53BP1 fluorescence intensity was lower in etoposide-treated *PPM1D*^⁺/ᵗʳ^ cells than in WT controls, consistent with the attenuated γH2AX response observed in these cells (shown in Fig. 4a). 53BP1 is an important DDR protein that accumulates at DNA double-strand breaks and helps regulate DNA repair pathway choice, particularly by promoting non-homologous end joining^39^. Previous studies have established that 53BP1 recruitment to damaged chromatin involves recognition of histone modifications and interactions with the H2AX C-terminal region^40,41^. In our study, GSK2830371 increased nuclear 53BP1 fluorescence in *PPM1D*^⁺/ᵗʳ^ NPCs at 37 nM, whereas the increase at 333 nM was not statistically significant, despite increased γH2AX fluorescence at both concentrations. These findings suggest different responses of γH2AX and 53BP1 to the inhibitor.

PPM1D regulates p53 phosphorylation, and GOF variants have previously been shown to impair p53-dependent checkpoint signaling^17,19^. In our study, however, no statistically significant differences in nuclear phospho-p53 fluorescence intensity were detected between WT and *PPM1D*^⁺/ᵗʳ^ cells at the examined recovery time points, despite the attenuated γH2AX response (shown in Fig. 4b). These findings raise the possibility that DDR-associated phosphorylation signals respond differently to *PPM1D* GOF in neural cells, although differential regulation of these components remains to be established. The pooled analysis of NPCs and neurons and the limited number of independent cell-line pairs may have obscured cell-type-specific responses. Further investigation of p53 phosphorylation and downstream checkpoint signaling in each cell type will be needed to determine whether PPM1D GOF affects p53-dependent responses in these models.

Several limitations should be considered. The iPSC-derived models do not capture the full complexity of the developing human brain, and the study included a limited number of independent cell-line pairs. DDR signaling was assessed using a single genotoxic agent, etoposide. Nuclear fluorescence measurements of γH2AX, 53BP1, and phospho-p53 do not directly establish DNA repair efficiency, genomic stability, or checkpoint function. Future studies should examine DNA repair efficiency and genomic stability, analyze phospho-p53 separately in NPCs and neurons, and determine whether PPM1D inhibition influences neuronal survival or function. Studies using physiological sources of DNA damage and more complex neural or animal models will be important for evaluating relevance to JdVS.

In summary, this study identifies attenuated γH2AX signaling following etoposide-induced DNA damage as a pharmacologically modifiable cellular phenotype associated with JdVS-linked *PPM1D* truncating variants in human iPSC-derived NPCs and neurons. These findings extend established research on PPM1D-mediated DDR regulation to human neural models of JdVS and provide a foundation for investigating whether altered DDR signaling contributes to neurodevelopmental dysfunction and whether PPM1D inhibitors could be used therapeutically in JdVS.

## Acknowledgement

We thank the Jansen-de Vries Syndrome Foundation for their work and the families who provided samples for iPSC development. We also thank the Human Pluripotent Stem Cell Core (Director Eric Bouhassira and Zi Yan) at Albert Einstein College of Medicine for preparing and characterizing the iPSC lines. We thank the Analytical Imaging Core Facility at Albert Einstein College of Medicine for providing resources and technical assistance.

## Statement of Ethics

This study protocol was reviewed and approved by the Albert Einstein College of Medicine and Montefiore Medical Center IRB, 1300 Morris Park Ave., Bronx, New York, 10461, USA, approval number 2023-15561 Written informed consent was obtained from participants and their parents or legal guardians before participation in the study.

## Author Contributions

A.S. co-wrote the manuscript and performed experiments. E.P. performed experiments and edited manuscript. H.G. developed the image analysis protocol. C.L. prepared the supplementary figure. H.L. conceived the experimental design and co-wrote the manuscript.

## Data Availability Statement

All data generated or analyzed during this study are included in this article and its supplementary material files.

## References

1. Kaplanis J, Samocha KE, Wiel L, et al. Evidence for 28 genetic disorders discovered by combining healthcare and research data. Nature. 2020;586(7831):757. doi:10.1038/S41586-020-2832-5

2. McRae JF, Clayton S, Fitzgerald TW, et al. Prevalence and architecture of de novo mutations in developmental disorders. Nature 2017 542:7642. 2017;542(7642):433–438. doi:10.1038/nature21062

3. Bourgeron T. From the genetic architecture to synaptic plasticity in autism spectrum disorder. Nat Rev Neurosci. 2015;16(9):551–563. doi:10.1038/NRN3992

4. Satterstrom FK, Kosmicki JA, Wang J, et al. Large-Scale Exome Sequencing Study Implicates Both Developmental and Functional Changes in the Neurobiology of Autism. Cell. 2020;180(3):568–584.e23. doi:10.1016/j.cell.2019.12.036

5. Sinnott-Armstrong N, Fields S, Roth F, et al. Understanding genetic variants in context. Elife. 2024;13:e88231. doi:10.7554/ELIFE.88231

6. Frenkel M, Raman S. Discovering mechanisms of human genetic variation and controlling cell states at scale. Trends Genet. 2024;40(7):587. doi:10.1016/J.TIG.2024.03.010

7. Ciccia A, Elledge SJ. The DNA Damage Response: Making It Safe to Play with Knives. Mol Cell. 2010;40(2):179–204. doi:10.1016/j.molcel.2010.09.019

8. Jackson SP, Bartek J. The DNA-damage response in human biology and disease. Nature 2009 461:7267. 2009;461(7267):1071–1078. doi:10.1038/nature08467

9. McKinnon PJ. DNA repair deficiency and neurological disease. Nat Rev Neurosci. 2009;10(2):100–112. doi:10.1038/NRN2559

10. Madabhushi R, Gao F, Pfenning AR, et al. Activity-Induced DNA Breaks Govern the Expression of Neuronal Early-Response Genes. Cell. 2015;161(7):1592–1605. doi:10.1016/j.cell.2015.05.032

11. Suberbielle E, Sanchez PE, Kravitz A V., et al. Physiologic brain activity causes DNA double-strand breaks in neurons, with exacerbation by amyloid-β. Nat Neurosci. 2013;16(5):613–621. doi:10.1038/NN.3356

12. Jovasevic V, Wood EM, Cicvaric A, et al. Formation of memory assemblies through the DNA-sensing TLR9 pathway. Nature. 2024;628(8006):145–153. doi:10.1038/S41586-024-07220-7

13. Caldecott KW. Single-strand break repair and genetic disease. Nat Rev Genet. 2008;9(8):619–631. doi:10.1038/NRG2380

14. Li Z, Du C, Zhang C, et al. Novel truncating variant of PPM1D penultimate exon in a Chinese patient with Jansen-de Vries syndrome. Mol Genet Genomic Med. 2020;8(3). doi:10.1002/mgg3.1120

15. Jansen S, Geuer S, Pfundt R, et al. De Novo Truncating Mutations in the Last and Penultimate Exons of PPM1D Cause an Intellectual Disability Syndrome. Am J Hum Genet. 2017;100(4):650–658. doi:10.1016/j.ajhg.2017.02.005

16. Wojcik MH, Srivastava S, Agrawal PB, et al. Jansen-DeVries Syndrome: Expansion of the PPM1D Clinical and Phenotypic Spectrum in 34 Families. Am J Med Genet A. 2023;191(7):1900. doi:10.1002/AJMG.A.63226

17. Kleiblova P, Shaltiel IA, Benada J, et al. Gain-of-function mutations of PPM1D/Wip1 impair the p53-dependent G1 checkpoint. J Cell Biol. 2013;201(4):511. doi:10.1083/jcb.201210031

18. Cha H, Lowe JM, Li H, et al. Wip1 directly dephosphorylates gamma-H2AX and attenuates the DNA damage response. Cancer Res. 2010;70(10):4112. doi:10.1158/0008-5472.CAN-09-4244

19. Lu X, Nannenga B, Donehower LA. PPM1D dephosphorylates Chk1 and p53 and abrogates cell cycle checkpoints. Genes Dev. 2005;19(10):1162–1174. doi:10.1101/GAD.1291305

20. Gräf JF, Mikicic I, Ping X, et al. Substrate spectrum of PPM1D in the cellular response to DNA double-strand breaks. iScience. 2022;25(9):104892. doi:10.1016/J.ISCI.2022.104892

21. Fiscella M, Zhang H, Fan S, et al. Wip1, a novel human protein phosphatase that is induced in response to ionizing radiation in a p53-dependent manner. Proc Natl Acad Sci U S A. 1997;94(12):6048–6053. doi:10.1073/PNAS.94.12.6048

22. Barnes J, Salas F, Mokhtari R, Dolstra H, Pedrosa E, Lachman HM. Modeling the neuropsychiatric manifestations of Lowe syndrome using induced pluripotent stem cells: defective F-actin polymerization and WAVE-1 expression in neuronal cells. Mol Autism. 2018;9(1). doi:10.1186/S13229-018-0227-3

23. Ran FA, Hsu PD, Wright J, Agarwala V, Scott DA, Zhang F. Genome engineering using the CRISPR-Cas9 system. Nat Protoc. 2013;8(11):2281–2308. doi:10.1038/NPROT.2013.143

24. Zhang Y, Pak CH, Han Y, et al. Rapid single-step induction of functional neurons from human pluripotent stem cells. Neuron. 2013;78(5):785–798. doi:10.1016/j.neuron.2013.05.029

25. Gilmartin AG, Faitg TH, Richter M, et al. Allosteric Wip1 phosphatase inhibition through flap-subdomain interaction. Nat Chem Biol. 2014;10(3):181–187. doi:10.1038/NCHEMBIO.1427

26. Miller PG, Sathappa M, Moroco JA, et al. Allosteric inhibition of PPM1D serine/threonine phosphatase via an altered conformational state. Nat Commun. 2022;13(1):3778. doi:10.1038/S41467-022-30463-9

27. Mirdita M, Schütze K, Moriwaki Y, Heo L, Ovchinnikov S, Steinegger M. ColabFold: making protein folding accessible to all. Nat Methods. 2022;19(6):679–682. doi:10.1038/S41592-022-01488-1

28. Pettersen EF, Goddard TD, Huang CC, et al. UCSF ChimeraX: Structure visualization for researchers, educators, and developers. Protein Sci. 2021;30(1):70–82. doi:10.1002/PRO.3943

29. Trott O, Olson AJ. AutoDock Vina: improving the speed and accuracy of docking with a new scoring function, efficient optimization, and multithreading. J Comput Chem. 2010;31(2):455–461. doi:10.1002/JCC.21334

30. Meller A, de Oliveira S, Davtyan A, Abramyan T, Bowman GR, van den Bedem H. Discovery of a cryptic pocket in the AI-predicted structure of PPM1D phosphatase explains the binding site and potency of its allosteric inhibitors. bioRxiv. Published online March 24, 2023. doi:10.1101/2023.03.22.533829

31. Paull TT, Rogakou EP, Yamazaki V, Kirchgessner CU, Gellert M, Bonner WM. A critical role for histone H2AX in recruitment of repair factors to nuclear foci after DNA damage. Current Biology. 2000;10(15):886–895. doi:10.1016/S0960-9822(00)00610-2

32. Macurek L, Lindqvist A, Voets O, Kool J, Vos HR, Medema RH. Wip1 phosphatase is associated with chromatin and dephosphorylates γH2AX to promote checkpoint inhibition. Oncogene 2010 29:15. 2010;29(15):2281–2291. doi:10.1038/onc.2009.501

33. Cunningham JL, Frankovich J, Dubin RA, et al. Ultrarare Variants in DNA Damage Repair Genes in Pediatric Acute-Onset Neuropsychiatric Syndrome or Acute Behavioral Regression in Neurodevelopmental Disorders. Dev Neurosci. Published online October 11, 2024:1–20. doi:10.1159/000541908

34. Vettiatil D, Soorajkumar A, Dubin RA, et al. Ultrarare Variants in DNA Damage Repair and Mitochondrial Genes in Pediatric Acute-Onset Neuropsychiatric Syndrome and Acute Behavioral Regression in Neurodevelopmental Disorders. medRxiv. Published online August 27, 2025. doi:10.1101/2025.08.27.25333852

35. Kahn JD, Miller PG, Silver AJ, et al. PPM1D-truncating mutations confer resistance to chemotherapy and sensitivity to PPM1D inhibition in hematopoietic cells. Blood. 2018;132(11):1095. doi:10.1182/BLOOD-2018-05-850339

36. Wu W, Hill SE, Nathan WJ, et al. Neuronal enhancers are hotspots for DNA single-strand break repair. Nature 2021 593:7859. 2021;593(7859):440–444. doi:10.1038/s41586-021-03468-5

37. Akamandisa MP, Nie K, Nahta R, Hambardzumyan D, Castellino RC. Inhibition of mutant PPM1D enhances DNA damage response and growth suppressive effects of ionizing radiation in diffuse intrinsic pontine glioma. Neuro Oncol. 2019;21(6):786. doi:10.1093/NEUONC/NOZ053

38. Meller A, de Oliveira S, Davtyan A, Abramyan T, Bowman GR, van den Bedem H. Discovery of a cryptic pocket in the AI-predicted structure of PPM1D phosphatase explains the binding site and potency of its allosteric inhibitors. bioRxiv. Published online March 24, 2023. doi:10.1101/2023.03.22.533829

39. Panier S, Boulton SJ. Double-strand break repair: 53BP1 comes into focus. Nat Rev Mol Cell Biol. 2014;15(1):7–18. doi:10.1038/NRM3719

40. Botuyan MV, Lee J, Ward IM, et al. Structural Basis for the Methylation State-Specific Recognition of Histone H4-K20 by 53BP1 and Crb2 in DNA Repair. Cell. 2006;127(7):1361. doi:10.1016/J.CELL.2006.10.043

41. Kelliher JL, Folkerts ML, Shen K V., et al. Evolved histone tail regulates 53BP1 recruitment at damaged chromatin. Nat Commun. 2024;15(1):4634. doi:10.1038/S41467-024-49071-W

