## Supplementary File for "PPM1D Gain-of-Function Variants Attenuate DNA Damage Response Signaling in Human Neural Cells"

**Supplementary Figures**

**Supplementary Fig. S1. Predicted structures of wild-type PPM1D and JdVS-associated truncating variants.**

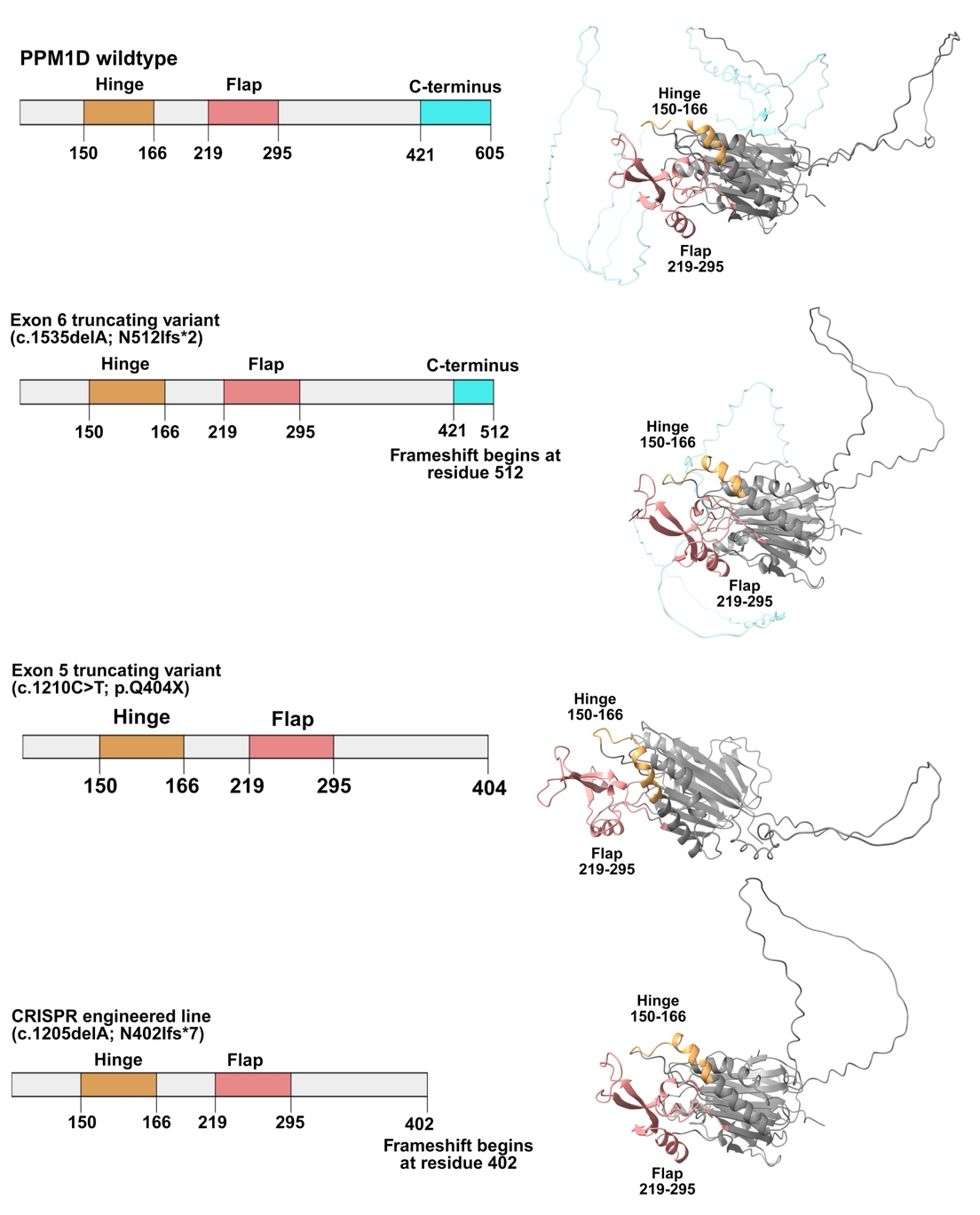

Linear protein schematics and ColabFold-predicted structures of wild-type PPM1D and the p.Q404X, p.N402Ifs*7, and p.N512Ifs*2 variants. The hinge (residues 150–166, orange) and flap (residues 219–295, pink) regions are highlighted, and the C-terminal region (residues 421–605 in WT) is shown in cyan. Low-confidence regions in the predicted structures are shown semi-transparently. For frameshift variants, the positions indicated in the linear schematics mark the onset of the frameshift rather than the final residue of the resulting protein.

**Supplementary Fig. S2. Predicted positioning of GSK2830371 near the hinge–flap interface of PPM1D.**

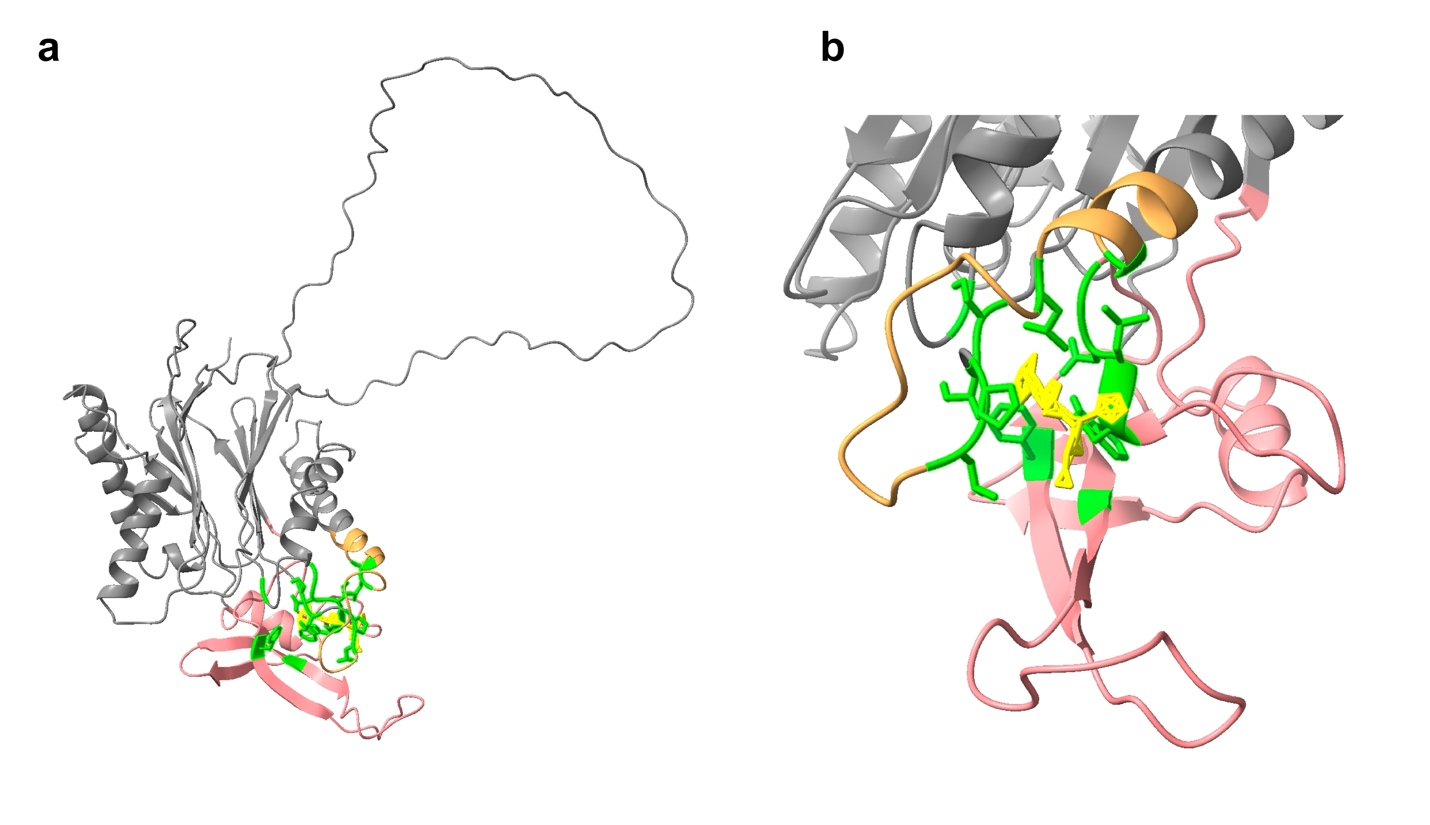

(a) Overall view of the ColabFold-predicted p.Q404X PPM1D structure showing the AutoDock Vina-modeled position of GSK2830371 (yellow). The hinge (residues 150–166) is highlighted in orange, the flap (residues 219–295) in pink, and the remaining protein structure in gray. Residues within 4 Å of the modeled inhibitor are highlighted in green. (b) Enlarged view of the proposed inhibitor-binding region showing the spatial arrangement of GSK2830371 relative to nearby residues. The docking search space was restricted to the previously proposed hinge–flap allosteric region.

**Supplementary Methods**

**Generation and characterization of iPSCs from peripheral blood CD34^+^ cells**

Human iPSC lines were generated from peripheral blood CD34^+^ hematopoietic stem/progenitor cells using the CytoTune-iPS 2.0 Sendai Reprogramming Kit (Invitrogen), following the manufacturer’s protocol and as previously described^1^ . Frozen peripheral blood mononuclear cells (PBMCs) were thawed 2 days before reprogramming (day −2) and cultured in STIF medium. On day 0, CD34+ cells were isolated by fluorescence-activated cell sorting using a FACSAria II instrument (BD Biosciences) and transduced with Sendai viral vectors encoding the reprogramming factors KLF4, OCT3/4, SOX2, and c-MYC in the presence of 4 µg/mL Polybrene.

Three days after transduction, cells were plated onto Matrigel-coated 24-well plates in StemSpan SFEM medium (STEMCELL Technologies). On day 7, half of the StemSpan SFEM medium was replaced, and on day 8 the medium was completely replaced. Cultures were subsequently maintained according to the reprogramming schedule. iPSC-like colonies were manually selected and passaged by mechanical dissection between days 21 and 28.

Individual iPSC clones were characterized by flow-cytometric analysis of the pluripotency markers SSEA3, SSEA4, TRA-1-60, and TRA-1-81. Pluripotency was further assessed by in vitro differentiation and immunohistochemical detection of markers representing the three germ layers, including α-fetoprotein, α-smooth muscle actin, and βIII-tubulin. RT-PCR was performed to assess residual Sendai viral sequences. Chromosomal analysis was performed, and no clonal chromosomal abnormalities were detected.

**CRISPR-Cas9 generation and validation of the PPM1D isogenic line**

A heterozygous truncating variant in exon 5 of PPM1D (c.1205delA; N402Ifs*7) was generated in a control human iPSC line using CRISPR-Cas9 gene editing. sgRNAs were cloned into pSpCas9(BB)-2A-Puro (Addgene plasmid #48139) for co-expression with Cas9 following the protocol described by Ran et al. (2013)^2^ . For clones with ambiguous Sanger sequencing results, PCR products were subcloned using the Original TA Cloning Kit (Invitrogen, catalog no. K2040-40) to isolate individual alleles prior to sequencing, allowing unambiguous identification of the heterozygous truncating variant.

**sgRNA insert preparation**

Lyophilized top- and bottom-strand oligonucleotides were resuspended to a final concentration of 100 µM. Both oligonucleotides were phosphorylated and annealed using T4 polynucleotide kinase (New England Biolabs, catalog no. M0201S), following the thermal-cycler conditions described in the CRISPR-Cas9 genome-engineering protocol. Annealed oligonucleotides were diluted 1:200 in preparation for cloning.

**Cloning of sgRNA into plasmid**

The ligation reaction contained diluted annealed oligonucleotides, 100 ng pSpCas9(BB)-2A-Puro plasmid, Tango buffer (Fermentas/Thermo Scientific, catalog no. BY5), DTT, ATP, FastDigest BbsI (Fermentas/Thermo Scientific, catalog no. FD1014), and T7 ligase (Enzymatics, catalog no. L602L). A self-ligation reaction without insert was included as a control. Reactions were performed using the thermal-cycler conditions described in the CRISPR-Cas9 genome-engineering protocol.

**Transformation**

The plasmid was transformed into Stbl3 competent cells according to the manufacturer’s protocol. Colonies were picked and expanded, and plasmid DNA was isolated using a QIAGEN Miniprep Kit. Each colony was validated by Sanger sequencing, and positive clones were subsequently expanded using a QIAGEN EndoFree Plasmid Midi Kit.

**Transfection of iPSCs**

Transfection was performed using the Thermo Fisher Scientific protocol “Transfection of pluripotent stem cells with Lipofectamine Stem reagent in mTeSR1 Medium on Geltrex matrix,” with minor modifications. iPSCs were cultured to approximately 80–85% confluency on Matrigel-coated 6-well plates. Cells were detached using ReLeSR (STEMCELL Technologies) according to the manufacturer’s protocol and resuspended in mTeSR1 supplemented with CloneR (STEMCELL Technologies). Cells were triturated to obtain clumps of approximately 3–5 cells, diluted to 1 × 10^5^ cells/mL, and plated at 1 mL per well onto Matrigel-coated 12-well plates (day 0).

On day 1, cells were examined for attachment, with a target confluency of 30–60% for transfection. For each transfection, two 1.5-mL tubes were prepared. Tube 1 contained 50 µL Opti-MEM I medium and 2 µL Lipofectamine Stem Reagent. Tube 2 contained 50 µL Opti-MEM I medium and 1 µg cloned plasmid. A separate reaction containing 1 µg GFP plasmid was prepared to assess transfection efficiency. The contents of Tube 2 were added to Tube 1, mixed, and incubated for 10 min at room temperature. The entire complex was then added to the iPSCs and incubated overnight.

On days 2 and 3, cells were partially fed with mTeSR1 supplemented with CloneR, and the GFP-transfected well was examined for transfection efficiency. On days 4 and 5, the medium was changed to mTeSR1 supplemented with 0.5 µg/mL puromycin. Once small colonies appeared, individual colonies were manually picked and transferred to Matrigel-coated 12-well plates for expansion and Sanger sequencing. Potential positive clones were further assessed using the Original TA Cloning Kit (Invitrogen, catalog no. K2040-40) according to the manufacturer’s protocol.

**Generation and selection of NGN2-expressing iPSCs**

Glutamatergic neurons were generated through doxycycline-inducible NGN2 overexpression using a laboratory protocol adapted from Zhang et al. (2013)^3^ . iPSCs were cultured on Matrigel-coated plates, and spontaneously differentiated regions were manually removed. Cells were dissociated using Accutase and plated at approximately 30,000 cells per well in 12-well plates in mTeSR1 supplemented with 10 µM ROCK inhibitor.

On the following day, cells were transduced with pLV-TRET-hNGN2-UBC-Puro (Addgene plasmid #61474) and FUdeltaGW-rtTA (Addgene plasmid #19780) lentiviral particles. Transduction was performed in mTeSR1 containing 8 µg/mL Polybrene and 10 µM ROCK inhibitor. Following 6 h incubation at 37°C, the medium was aspirated, cells were washed with DPBS, and fresh mTeSR1 was added.

Puromycin selection was initiated on day 3 using 1 µg/mL puromycin, followed by 2 µg/mL on days 4 and 5 and 1 µg/mL on day 6. From day 7 onward, cultures were maintained in 0.5 µg/mL puromycin with daily feeding until NGN2-positive iPSC colonies were sufficiently expanded for neuronal differentiation.

**Differentiation of NGN2-expressing iPSCs into glutamatergic neurons**

One day before neuronal induction, 24-well plates and 12-mm coverslips were coated with 50 µg/mL poly-L-ornithine in 50 mM borate buffer for 3 h at 37°C. Wells were washed twice with sterile water and subsequently coated with 20 µg/mL laminin in DMEM/F12 overnight at 4°C.

On day 0, NGN2-expressing iPSCs were dissociated using Accutase to generate a single-cell suspension. Approximately 20,000 cells were plated per well in 24-well plates in mTeSR1 supplemented with 4 µg/mL doxycycline and 10 µM ROCK inhibitor.

On day 1, cells were transitioned to initial NGN2 differentiation medium consisting of DMEM/F12 supplemented with 1% penicillin/streptomycin, N2 (1:100), non-essential amino acids (1:100), and 4 µg/mL doxycycline. NT-3 (10 ng/mL), BDNF (10 ng/mL), and laminin (0.2 µg/mL) were added fresh at the time of feeding.

On day 3, cultures were transitioned to final NGN2 differentiation medium consisting of Neurobasal medium supplemented with B27 containing vitamin A (1:50), GlutaMAX (1:100), 1% penicillin/streptomycin, 4 µg/mL doxycycline, 10 ng/mL NT-3, and 10 ng/mL BDNF.

From day 5 through days 21–28, neurons were maintained with partial medium changes every other day. For 24-well cultures, approximately 200 µL conditioned medium was removed and replaced with 225 µL fresh final differentiation medium. Neurons were used for downstream experiments at approximately day 24 of differentiation.

**PPM1D inhibitor treatment**

Cells were pretreated with the allosteric PPM1D inhibitor GSK2830371 for 24 h before induction of DNA damage. GSK2830371 was evaluated at concentrations of 37 nM and 333 nM^4^ . Both PPM1D mutant and corresponding control cells were included in the inhibitor experiments.

Following 24 h of inhibitor treatment, cells were exposed to 20 µM etoposide for 1 h and allowed to recover for 30 min before processing for immunocytochemical analysis of γH2AX and 53BP1. DDR responses following inhibitor treatment were quantified using fluorescence-intensity measurements. The concentration-dependent effects of GSK2830371 were evaluated to determine whether pharmacological inhibition of PPM1D modified the attenuated DDR signaling phenotype observed in PPM1D mutant cells.

**PPM1D structural modeling and visualization**

The reference amino acid sequence of human PPM1D (UniProt accession O15297, isoform 1) was obtained from UniProt. Sequences corresponding to wild-type PPM1D and the JdVS-associated variants p.Q404X, p.N402Ifs*7, and p.N512Ifs*2 were used for structural prediction. Predicted protein structures were generated using ColabFold and exported as Protein Data Bank files for visualization and comparison in UCSF ChimeraX^5,6^.

Wild-type PPM1D was used as the reference for comparison with each truncating variant. Predicted structures were displayed using a cartoon representation and oriented consistently to facilitate comparison of structural features. The hinge and flap regions were highlighted based on previously characterized structural features of PPM1D and their reported involvement in conformational regulation and allosteric inhibition by GSK2830371^4,7^. The predicted WT and mutant structures were compared descriptively to assess retention of these regions following C-terminal truncation.

Structural superposition of WT and p.Q404X PPM1D was performed using UCSF ChimeraX to evaluate differences in their predicted three-dimensional conformations. Cα root-mean-square deviation (RMSD) was calculated for the pruned atom pairs (316 matched pairs) and all matched atom pairs (403 pairs). The comparison included assessment of the conserved catalytic core and N-terminal loop (residues 39–95).

Molecular docking of GSK2830371 to the predicted WT and p.Q404X PPM1D structures was performed using AutoDock Vina^8^. The docking search space was restricted to the previously proposed hinge–flap allosteric region^9^ . The inhibitor pose with the most favorable predicted docking score was selected for visualization. Residues within 4 Å of the modeled inhibitor were identified using UCSF ChimeraX. The docking analysis was used to examine possible inhibitor positioning within the predefined region rather than independently identify a binding site.

Structural predictions were used to provide supportive context for the pharmacological inhibition experiments and were not used to infer direct GSK2830371 binding, binding affinity, or protein dynamics in the mutant proteins. The structural superposition and docking analyses were computational predictions and were not experimentally validated. **References**

1.	Olivier E, Qiu C, Bouhassira EE. Novel, high-yield red blood cell production methods from CD34-positive cells derived from human embryonic stem, yolk sac, fetal liver, cord blood, and peripheral blood. *Stem Cells Transl Med*. 2012;1(8):604-614. doi:10.5966/SCTM.2012-0059

2.	Ran FA, Hsu PD, Wright J, Agarwala V, Scott DA, Zhang F. Genome engineering using the CRISPR-Cas9 system. *Nat Protoc*. 2013;8(11):2281-2308. doi:10.1038/NPROT.2013.143

3.	Zhang Y, Pak CH, Han Y, et al. Rapid single-step induction of functional neurons from human pluripotent stem cells. *Neuron*. 2013;78(5):785-798. doi:10.1016/j.neuron.2013.05.029

4.	Miller PG, Sathappa M, Moroco JA, et al. Allosteric inhibition of PPM1D serine/threonine phosphatase via an altered conformational state. *Nat Commun*. 2022;13(1):3778. doi:10.1038/S41467-022-30463-9

5.	Mirdita M, Schütze K, Moriwaki Y, Heo L, Ovchinnikov S, Steinegger M. ColabFold: making protein folding accessible to all. *Nat Methods*. 2022;19(6):679-682. doi:10.1038/S41592-022-01488-1

6.	Pettersen EF, Goddard TD, Huang CC, et al. UCSF ChimeraX: Structure visualization for researchers, educators, and developers. *Protein Sci*. 2021;30(1):70-82. doi:10.1002/PRO.3943

7.	Meller A, De Oliveira S, Davtyan A, Abramyan T, Bowman GR, van den Bedem H. Discovery of a cryptic pocket in the AI-predicted structure of PPM1D phosphatase explains the binding site and potency of its allosteric inhibitors. *Front Mol Biosci*. 2023;10:1171143. doi:10.3389/FMOLB.2023.1171143/TEXT

8.	Trott O, Olson AJ. AutoDock Vina: improving the speed and accuracy of docking with a new scoring function, efficient optimization, and multithreading. *J Comput Chem*. 2010;31(2):455-461. doi:10.1002/JCC.21334

9.	Meller A, de Oliveira S, Davtyan A, Abramyan T, Bowman GR, van den Bedem H. Discovery of a cryptic pocket in the AI-predicted structure of PPM1D phosphatase explains the binding site and potency of its allosteric inhibitors. *bioRxiv*. Published online March 24, 2023. doi:10.1101/2023.03.22.533829
